# An electrochemical biosensor for glucocorticoid monitoring in Asian elephant *(Elephas maximus)* serum extracts: a proof of concept

**DOI:** 10.64898/2026.12.08.772169

**Authors:** Shadrack O. Aboagye, Rawda Shehata Ismail, Yang Wei, Ruth Bentley, Katie L. Edwards, Samantha J. Ward

**Author notes:** Contact for correspondence and request for reprints.

## Abstract

Cortisol informs welfare assessment in managed species, yet reference immunoassays rely on centralised laboratories that delay results. We developed a label-free electrochemical impedance immunosensor on screen-printed carbon electrodes to support rapid glucocorticoid monitoring. Electrografting of 4-carboxybenzenediazonium formed a covalent carboxyphenyl layer, allowing EDC/NHS coupling to anchor an anti-cortisol monoclonal antibody before blocking remaining sites with bovine serum albumin. Using a ferri/ferrocyanide redox probe, target binding was transduced as a percentage shift in charge-transfer resistance (Δ*R_ct_*%). In buffer, the sensor followed a Langmuir binding isotherm (*K*_app_ = 0.34 nM), detecting cortisol from 1 nM with a practical limit of detection between 0.1 and 1 nM and a 3.6-fold signal over a no-antibody control at 100 nM ( *p* = 0.011 ). Because the capture antibody cross-reacts with cortisone and structurally related steroids, the readout reports total immunoreactive glucocorticoid load expressed in cortisol equivalents. We evaluated serum extracts from three zoo-housed Asian elephants (*Elephas maximus*) spanning four physiological states: dexamethasone suppression, normal low, normal high, and fatal illness. Mean Δ*R_ct_*% ranked all four extracts in the exact order of the reference enzyme immunoassay (*ρ* = 1.00, *n* = 4), though matrix departure from the buffer curve currently restricts analysis to rank ordering. Validated against reference assays with matrix-matched calibration across larger cohorts, this approach could support faster clinical and welfare decisions for managed animals.

## Introduction

Stress is a natural and inevitable experience for both captive and wild animals but it is also widely acknowledged that captive animals may be exposed to a range of stressors that are not experienced by their wild counterparts, and vice versa. The artificial and anthropocentric nature of captive life has the potential to elicit a stress response (Morgan and Tromborg 2007), where repeated or prolonged activation of the stress response can directly jeopardise their conservation value, disrupting the reproductive cycle, inhibiting the immune response and altering behavioural responses (Charmandari *et al*. 2005; Romero and Butler 2007). However, an environment lacking appropriate challenge may impair welfare by promoting boredom(Burn 2017; Meagher and Mason 2012) and limiting the development of coping capacity (Meehan and Mench 2007; Villalba and Manteca 2019; Zulkifli and Siegel 1995) and so a thorough understanding of how individuals perceive and respond to their environment is crucial for animal care. Moreover, good welfare standards provide opportunities to understand species’ needs and adapt management practices to ensure individuals and populations under human care can thrive. Elephants are a characteristic megafauna, being popular in zoos and drawing significant research attention in comparison to most other taxa (Hosey *et al*. 2020). Despite their popularity, challenges remain when it comes to meeting the needs of these large, complex and long-lived mammals (Doyle *et al*. 2024). There is also an increasing volume of research focusing on stress physiology in captive elephants, with numerous studies employing glucocorticoid monitoring to investigate the effects of husbandry, social environments, management practices and life-history events on welfare (Brown *et al*. 2019; Glaeser *et al*. 2020; Pokharel and Brown 2023), as well as the normal role of glucocorticoids in natural physiological processes such as reproduction (Edwards *et al*. 2026; Fanson *et al*. 2014).

Both enzyme-immunoassays (EIA) and radio-immunoassays (RIA) are popular methods of quantifying hypothalamic-pituitary-adrenal (HPA) axis activity in wildlife and domesticated animals. RIA has historically been regarded as being a more cost-effective and reliable method (Ghassemi Nejad *et al*. 2020). However, EIA has become popular for being safer, less labour intensive and potentially more sensitive (Yadav *et al*. 2013). A review of 130 articles focusing on glucocorticoid responses to stressors in both Asian (*Elephas maximus*) and African (*Loxodonta africana* and *Loxodonta cyclotis*) elephants reported a significant transition from RIA to EIA in Asian elephants (Pokharel and Brown 2023). Despite the analytical reliability of laboratory-based assays such as EIA and RIA, their application in proactive animal welfare management remains constrained by several practical limitations. In most zoological settings, glucocorticoid monitoring relies on the collection of faecal samples, which must be identified to an individual, stored appropriately, transported to a specialist laboratory and subsequently processed using multi-stage extraction and assay procedures (Palme 2019). This process can result in delays before results are available, increasing both financial costs and logistical demands associated with sample collection, storage, shipping and specialist laboratory analysis. Furthermore, because faecal glucocorticoid metabolites represent hormone concentrations excreted several hours, and in some species days, after activation of the HPA axis, the information obtained is inherently retrospective (Palme *et al*. 1996). Consequently, zoo welfare teams are unable to incorporate physiological changes in real time, limiting their capacity to rapidly investigate the consequences of acute stressors, evaluate the immediate effects of management interventions, or implement timely welfare improvements beyond the use of established behavioural measures. Furthermore, the dependence on periodic sampling therefore provides only intermittent snapshots of an animal’s physiological state, rather than continuous monitoring, creating a significant gap between the occurrence of a potential stressor and the availability of actionable information. Emerging biosensor technologies have the potential to address these limitations by providing rapid, near real-time endocrine data without the delays associated with faecal collection and laboratory processing, thereby supporting more responsive and evidence-based welfare management.

Disposable electrochemical immunosensors have demonstrated rapid cortisol detection in human saliva (Kämäräinen *et al*. 2018), human plasma (Kaushik *et al*. 2014), and artificial biofluids (Tuteja *et al*. 2018a), with reviews detailing their clinical potential (Kaushik *et al*. 2014). However, veterinary applications remain scarce, limited largely to saliva testing in trainee guide dogs (Perkins *et al*. 2021a). No electrochemical immunosensor has yet been evaluated in captive wildlife such as elephants, leaving it unknown whether buffer calibrations translate to extracted wildlife serum. Asian elephants provide an ideal model for this evaluation given their extensive comparative endocrinology literature.

Label-free electrochemical impedance spectroscopy (EIS) on screen-printed carbon electrodes (i.e. an electrochemical biosensor) provides a simple, reagent-free transduction mechanism well suited to point-of-care testing, eliminating the need for enzyme labels or secondary antibodies while converting surface binding directly into an electrical signal. Here, we test whether an impedimetric immunosensor can rank glucocorticoid load in Asian elephant serum extracts. Electrografting of 4-carboxybenzenediazonium forms a covalent carboxyphenyl layer on the carbon surface (Bélanger and Pinson 2011; Delamar *et al*. 1992), allowing carbodiimide coupling (EDC/NHS) to anchor an anti-cortisol monoclonal antibody (Hermanson 2013). Binding modulates the interfacial charge-transfer resistance of a ferri/ferrocyanide redox probe. Because the capture antibody cross-reacts with structurally related steroids such as cortisone, the sensor reports total immunoreactive glucocorticoid load expressed in cortisol equivalents, consistent with standard wildlife immunoassay reporting.

This study pursues three objectives: characterising the modified electrode surface, defining analytical performance in buffer, and comparing four serum extracts from three Asian elephants against a reference immunoassay. Conducted through a collaboration between the School of Animal, Rural and Environmental Sciences (ARES) and the Medical Technologies Innovation Facility (MTIF) at Nottingham Trent University (NTU) alongside Chester Zoo, this work establishes proof of concept for the sensing method without drawing welfare conclusions about individual animals.

## Materials and methods

### Ethical considerations and sample provenance

The School of Animal, Rural and Environmental Sciences ethical group gave a favourable opinion for the project under code 2700223. All animal and sample details followed ARRIVE 2.0 (Sert *et al*. 2020) and PREPARE (Smith *et al*. 2018) guidelines.

Trained veterinary staff at Chester Zoo, UK, collected four serum samples from three Asian elephants (*Elephas maximus*) during clinical care or routine preventive practice. No animal underwent any procedure for this study, which used archived serum only.

Elephant A, a female aged 3 years 2 months, died from elephant endotheliotropic herpesvirus 1A (EEHV1A) haemorrhagic disease (Drake *et al*. 2020) 3 days after qPCR detected the virus. Staff collected sample 1 shortly post-mortem (fatal case). Elephant B, a female, provided two samples: sample 2 at 2 years 3 months under general anaesthesia, 12 days after EEHV1A viraemia detection and 3 days after intravenous dexamethasone sodium phosphate 0.1 mg/kg (dexamethasone-treated); sample 4 at 6 years 5 months when clinically healthy (normal high). Elephant C, a male aged 22 years, showed no clinical signs when sample 3 was collected (normal low).

### Sensor fabrication

All sensors were built on screen-printed carbon electrodes (DRP-110, Metrohm DropSens: 4 mm working electrode, carbon counter, Ag pseudo-reference). The capture antibody, a mouse monoclonal anti-cortisol IgG (clone F4P1A3, MAB1479, Merck Millipore), binds cortisol and cross-reacts with cortisone (100%), 11-deoxycortisol (55%), and prednisolone (45%). Cortisol standard (1 mg/mL in methanol, Sigma-Aldrich C-106-1ML) served as the primary stock. All solutions used ultrapure water (18.2 MΩ·cm).

### Step 1: Carbon pretreatment

We rinsed each electrode with 5 mL ultrapure water at 45 °C and dried under N₂. Electrochemical cycling in 0.5 M H₂SO₄ (10 cycles, −0.5 to +1.2 V, 100 mV/s) removed binder residue and exposed fresh carbon sites. A cyclic voltammogram in 5 mM [Fe(CN)₆]³⁻/⁴⁻ in 0.1 M KCl (50 mV/s, cycle 3) recorded the bare-electrode anodic peak current (*I_p_*_,*a*_), peak separation (ΔE*_p_*) and formal potential (E°′).

#### Step 2: 4-CBD electrografting

Two cathodic scans (+0.2 to −0.8 V, 100 mV/s) in ice-cold 1 mM 4-carboxybenzenediazonium tetrafluoroborate (4-CBD, 235.93 g/mol, ATEH03AB2BE4) in 0.1 M H₂SO₄ (prepared fresh, used within 30 min of stock preparation) reduced the diazonium cation to an aryl radical at the electrode surface (Bélanger and Pinson 2011; Delamar *et al*. 1992). The radical coupled to carbon through a C–C bond, leaving a terminal carboxyl group for amide coupling. We then immediately rinsed with 5 mL ultrapure water for 10 s, followed by 5 mL absolute ethanol for 5 s to remove physisorbed aryl species, and dried under N₂.

### Grafting gate

We accepted a card only if the cycle 1 cathodic wave appeared between −0.1 and −0.5 V and the cycle 2 wave fell to ≤ 30 % of the cycle 1 peak current, which confirmed layer formation.

### Step 3: Blocking check

A voltammogram in redox probe (5 mM [Fe(CN)₆]³⁻/⁴⁻ in 0.1 M KCl / 10 mM PBS pH 7.4, −0.4 to +0.8 V, 50 mV/s, cycle 3 analysed) on the grafted card gave the anodic peak current (*I_p_*_,*a*_) grafted. We report blocking descriptively as *S*% 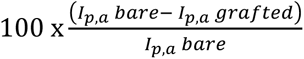, using the bare value from Step 1 for the same card.

### Step 4: EDC/NHS activation

EDC (9.59 mg, 0.010 mol/L, Sigma 03450) and NHS (14.39 mg, 0.025 mol/L, Sigma 130672) in 5 mL of 0.1 M MES pH 6.0 (prepared fresh, on ice, used within 15 min) activated surface carboxyls into amine-reactive NHS esters (Hermanson 2013). We pipetted 50 µL onto the electrode, incubated 30 min at room temperature, then rinsed with 3 × 1 mL 0.1 M MES pH 6.0 and 3 × 1 mL PBS pH 7.4.

### Step 5: Antibody immobilisation

Anti-cortisol IgG (50 µg/mL, prepared fresh in cold PBS by diluting MAB1479 stock 1:20, thawed on ice, used within 2 h) formed amide bonds with surface NHS esters. We pipetted 50 µL, sealed with parafilm, incubated 1 h at 4 °C in a humid chamber, rinsed gently with PBS for 10 s, and dried under N₂.

### Step 6: BSA blocking

Bovine serum albumin (1 % w/v in PBS pH 7.4, prepared fresh daily, Sigma A7906) capped unreacted NHS esters and exposed carbon. We pipetted 50 µL, incubated 30 min at room temperature under a petri dish lid, rinsed gently with PBS for 15 s, and dried under N₂. Sensors were used same-day; if stored, kept sealed at 4 °C for ≤24 h.

### Electrochemical measurements and equivalent-circuit fitting

An Autolab potentiostat (Metrohm) controlled by NOVA v2.1.9 ran all measurements at room temperature. Impedance spectra spanned 100 kHz to 0.1 Hz (10 points per decade, 10 mV RMS) at the formal potential (E°′) from each electrode’s baseline CV. The probe solution held 5 mM [Fe(CN)₆]³⁻/⁴⁻ in 0.1 M KCl / 10 mM PBS pH 7.4, prepared fresh, stored at 4 °C in the dark for one week.

We fitted every spectrum to the circuit R(Q[RW]): solution resistance (Rs) in series with constant phase element (Q) in parallel with charge-transfer resistance (Rct) and Warburg element (W). One fit-quality criterion (χ²) applied to all 24 cards. A fit was accepted when χ² ≤ 0.02.

Each card gave a baseline *Rct,0* after BSA blocking and 60 s equilibration in redox probe. The endpoint *Rct,1* was recorded after exactly 30 min cortisol incubation, rinsing with PBS for 5 s, and 60 s equilibration in redox probe. The response for each card is:

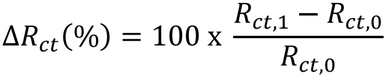

We report ΔRct without blank subtraction. Because the antibody cross-reacts with cortisone, the readout reports total immunoreactive glucocorticoid load in cortisol equivalents.

### Calibration and specificity controls

We diluted cortisol standard in PBS pH 7.4 to six levels: 0.1, 1, 5, 10, 50 and 100 nM, and measured each on n = 3 independent sensors. Two controls (no-antibody at 100 nM, blank at 0 nM) also ran at n = 3, giving 24 cards total across three test days (day 1: 10, 50, 100 nM and controls; day 2: 0.1, 1 nM; day 3: 5 nM).

### Elephant serum extracts and reference immunoassay

Chester Zoo extracted each sample with ethyl acetate (100 µL serum + 500 µL ethyl acetate, vortexed 2 min, separated 5 min, frozen, solvent decanted, repeated twice, combined and dried at 50 °C under air, stored at −20 °C).

The reference immunoassay used extracts diluted 2-fold in a double-antibody EIA modified from (Edwards *et al*. 2019): goat anti-rabbit IgG secondary (A009, Arbor Assays), polyclonal rabbit anti-cortisol (R4866, C. Munro, UC Davis), and cortisol-HRP conjugate. Samples were analysed in duplicate, with CVs < 10 %, and standards spanned 0.078–20 ng/mL. Cross-reactivity of the anti-cortisol antibody have been published elsewhere (Fanson *et al*. 2013). Sample 1 (fatal case) exceeded the top standard, so we report it as a lower bound. Cortisol molar mass was taken as 362.46 g/mol.

For sensor measurements, we reconstituted each dried extract in 200 µL PBS pH 7.4 (×2 dilution of original serum). Tubes were warmed sealed for 15 min, vortexed (60 s), sonicated (5 min), vortexed (30 s), centrifuged (2 min, 2,000 × g), and split into three 60 µL aliquots (one per test day). Each aliquot was thawed once.

Before functionalisation, we screened every remaining card by CV and rejected those with ΔEp > 200 mV or Ip,a outside ±15 % of the lot median, selecting the 15 cards closest to the median. Across three test days, we ran one card per sample alongside one 10 nM check card (n = 3 per sample). We randomised the read order within each day and ensured fabrication, incubation, and readouts matched the calibration protocol.

### Statistical analysis

All analyses used MATLAB (R2026a) with the Statistics and Machine Learning Toolbox. Data are reported as mean ± SD of three sensors.

One-sided Welch t-test compared each standard with the blank and then we used the Holm method to correct our comparisons. Detection threshold conformed to p < 0.05. Limit of detection (LOD) was reported as the interval between highest undetected and lowest detected standard.

Non-linear least-squares fitted a Langmuir isotherm to all individual cards:

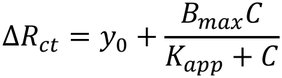

Model selection between the primary binding fit and the Hill equation relied on AICc, with 95% confidence intervals for *K*_app_ determined by 1,000 bootstrap resamples within concentration levels.

Specificity was confirmed using two-sided Welch’s t-tests comparing the sensor against a no-antibody control (at 100 nM) and the blank. Batch quality control tracked baseline *R*_ct,0_ variability across cards (CV), day-to-day stability (one-way ANOVA), and baseline dependence against Δ*R*_ct_ (Pearson correlation).

The mean Δ*R*_ct_ values from four elephant extracts were compared with diluted references via Spearman rank correlation (*n* = 4, descriptive); pronounced matrix effects prevented calibration against the PBS curve, leaving responses unconverted.

## Results

### Surface modification and impedance

Electrografting lowered the anodic ferri/ferrocyanide peak current by about 40 % relative to the bare electrode (Fig. 1a; cycle 3). Nyquist traces of the bare electrode, the no-antibody control, and the full sensor at 100 nM differed markedly in semicircle diameter (Fig. 1b). The bare electrode arc spanned under 1 kΩ, while the no-antibody control at 100 nM reached about 8.5 kΩ and the full sensor at 100 nM reached about 11.5 kΩ. The R(Q[RW]) circuit used for all fits is shown in Fig. 1c.

**Figure 1.**
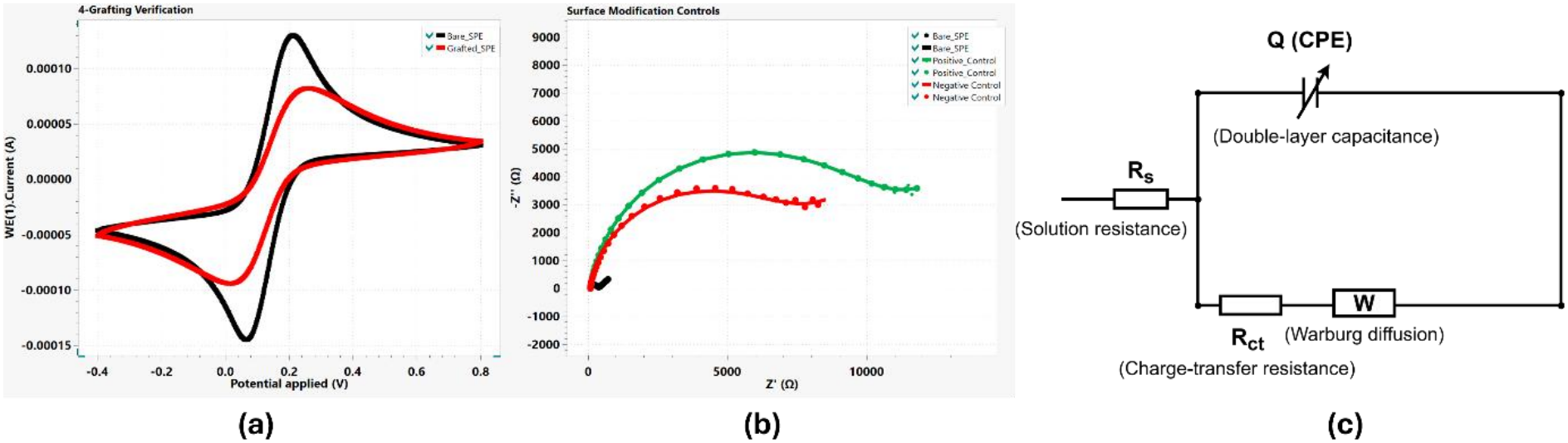
Surface modification and impedance of the cortisol immunosensor on screen-printed carbon electrodes (DRP-110). (a) Cyclic voltammograms (50 mV/s, 5 mM [Fe(CN)₆]³⁻/⁴⁻ in 0.1 M KCl) of the bare electrode and after 4-CBD electrografting. (b) Nyquist plots of the bare electrode (SPE), the no-antibody control (negative control) and the full sensor after 100 nM cortisol (Positive control). Circles show measured data and lines show fits. (c) Equivalent circuit used for fitting: solution resistance (*R_s_*), constant phase element (Q), charge-transfer resistance (*R_ct_*) and Warburg diffusion (W). EIS: 100 kHz to 0.1 Hz, 10 mV RMS, in 5 mM [Fe(CN)₆]³⁻/⁴⁻, 0.1 M KCl and 10 mM PBS pH 7.4.

### Specificity

At 100 nM, the full sensor gave ΔRct = 19.42 ± 2.71 %. The no-antibody control gave 5.47 ± 0.36 %, a 3.6-fold difference (Welch p = 0.011; Fig. 2). The no-antibody control sat 1.1 percentage points above the blank (4.35 ± 0.27 %; p = 0.015), confirming that specific antibody binding accounted for 13.9 of the 19.4 percentage points measured at 100 nM.

**Figure 2.**
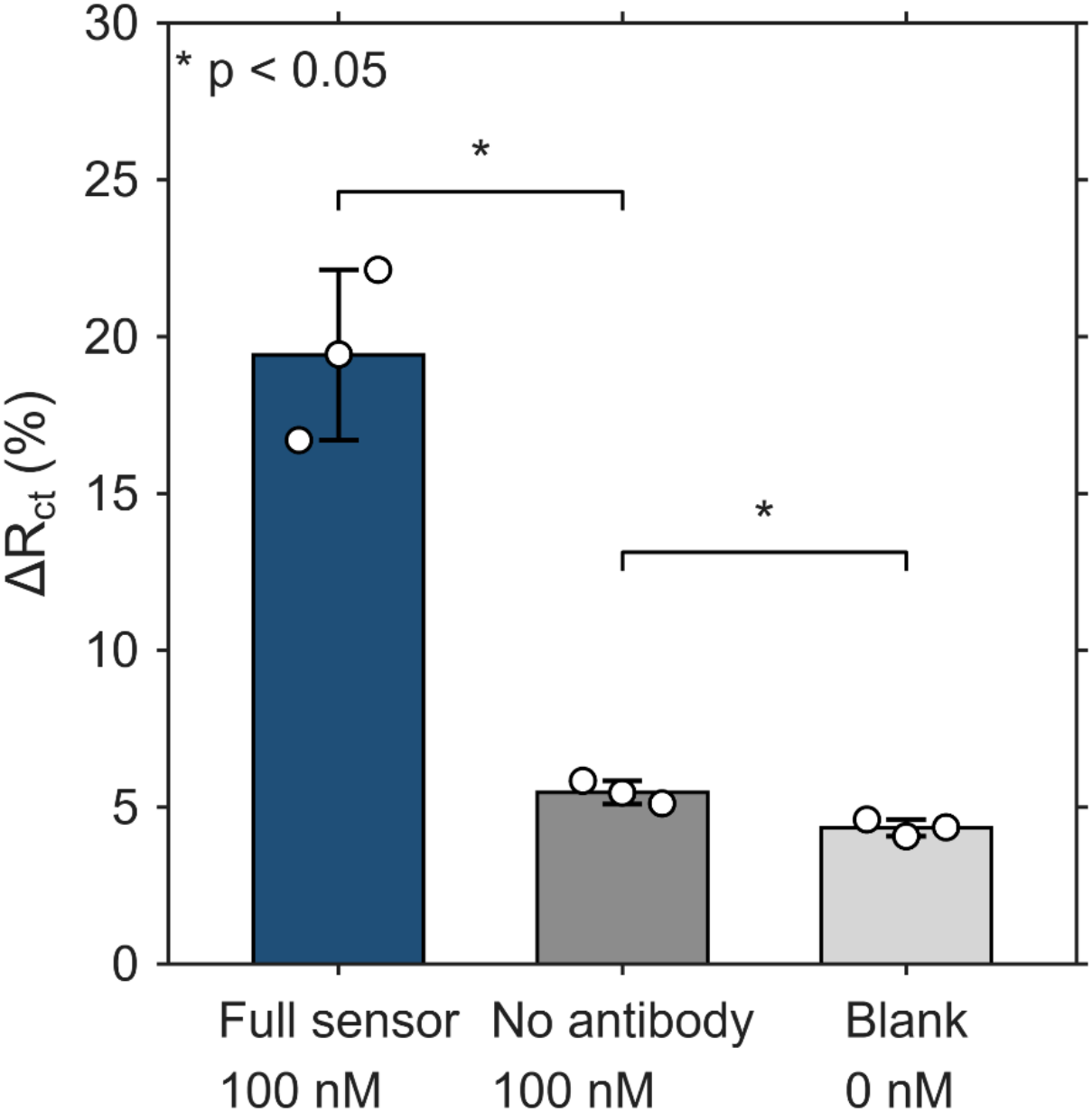
Specificity controls for the cortisol immunosensor. *ΔR_ct_* (%) for the full sensor at 100 nM cortisol, the no-antibody control at 100 nM and the blank (0 nM). Bars show mean ± SD and circles show individual sensors (n = 3 per condition). Asterisks mark two-sided Welch tests, * p < 0.05: full sensor against no antibody (p = 0.011) and no antibody against blank (p = 0.015).

### Dose response and detection

Table 1 lists the response at each level. Response rose with cortisol concentration and levelled off above ∼1 nM (Fig. 3). Holm-adjusted tests against the blank detected every level from 1 nM upwards. The 0.1 nM level did not differ from the blank (p = 0.19). The mean at 5 nM (13.77 %) sat below the mean at 1 nM (14.99 %), within the replicate spread.

**Figure 3.**
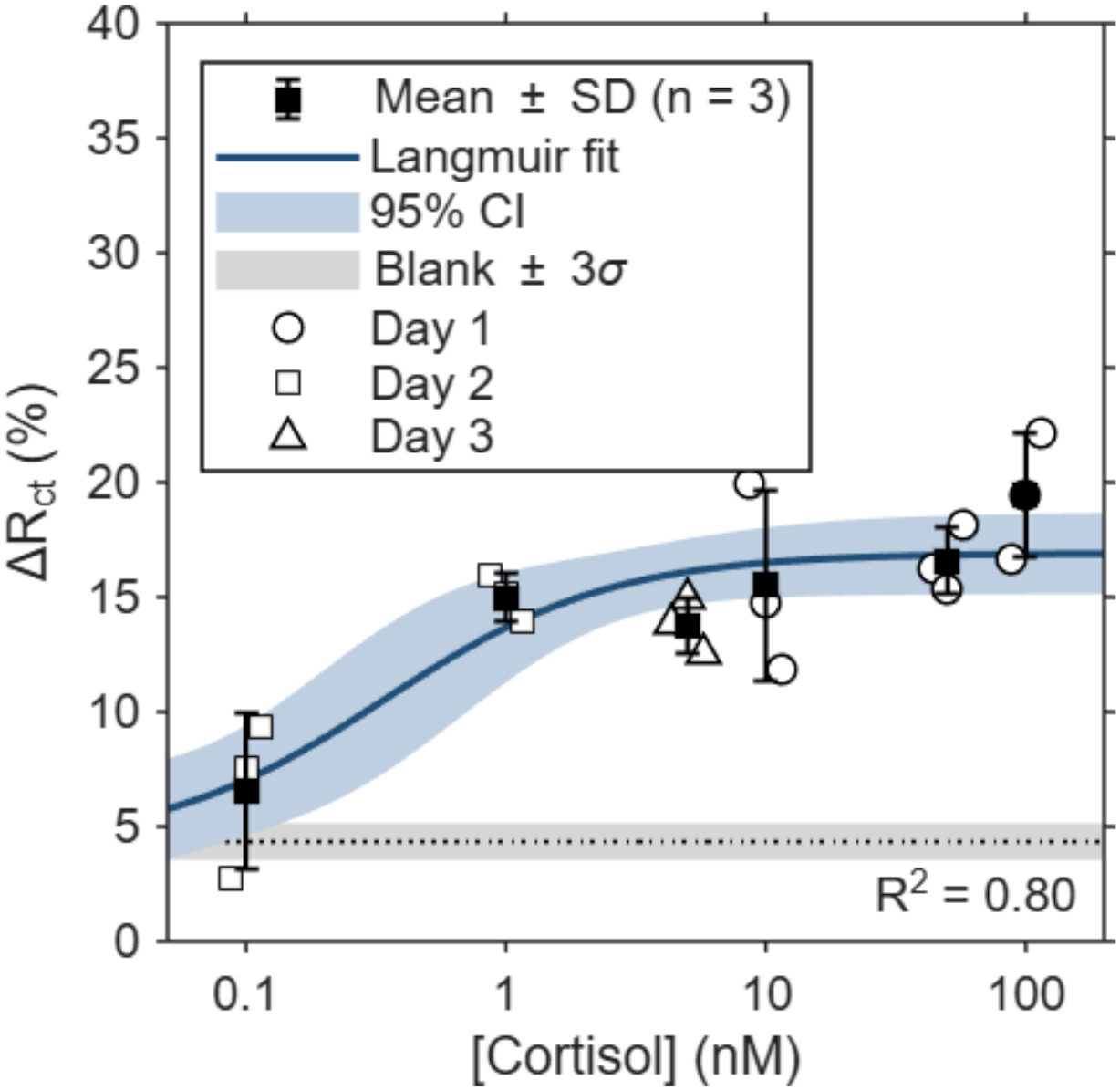
Calibration of the cortisol immunosensor in PBS pH 7.4 (0.1 to 100 nM; n = 3 sensors per level). Filled squares show mean ± SD. Open symbols show individual sensors, with shape indicating test day (circle, day 1; square, day 2; triangle, day 3). The solid line is the Langmuir fit, *ΔR_ct_* = y₀ + *B_max_*·c/(*K_app_* + c), with R² = 0.80. The shaded band is its 95 % confidence interval. The grey band and dotted line show the blank mean ± 3σ (4.35 ± 0277 %). Individual points are offset horizontally within each level for legibility.

**Table 1.** Sensor response at each cortisol level, with the blank. Values are mean ± SD of three independent sensors per level. p: one-sided Welch test against the blank. *p_Holm_*: p adjusted by the Holm method for six comparisons. CV, coefficient of variation of the replicate sensors.

| **Cortisol (nM)** | **n** | ***ΔR<sub>ct</sub>* (%), mean ± SD** | **CV (%)** | **Holm-adjusted p vs blank** |
|---|---|---|---|---|
| 0 (blank) | 3 | 4.35 ± 0.27 | 6 | n/a |
| 0.1 | 3 | 6.54 ± 3.40 | 52 | 0.19 |
| 1 | 3 | 14.99 ± 1.04 | 7 | 0.006 |
| 5 | 3 | 13.77 ± 1.20 | 9 | 0.009 |
| 10 | 3 | 15.51 ± 4.11 | 27 | 0.042 |
| 50 | 3 | 16.58 ± 1.43 | 9 | 0.009 |
| 100 | 3 | 19.42 ± 2.71 | 14 | 0.015 |

A Langmuir isotherm fitted to the individual cards gave *B_max_* = 12.8 ± 1.6 % and *K_app_* = 0.34 nM (bootstrap 95 % CI 0.15 to 0.57 nM), with R² = 0.80. The Langmuir model gave a lower AICc than the Hill model (104.6 vs 107.5). The LOD lies between 0.1 and 1 nM. Table 2 summarises the figures of merit.

**Table 2.** Figures of merit for the cortisol immunosensor. Langmuir fit to individual cards (n = 3 per level, 24 cards in total). CI, bootstrap 95 % confidence interval; R², coefficient of determination; CV, coefficient of variation. The LOD lies between 0.1 and 1 nM.

| **Parameter** | **Value** |
|---|---|
| Tested range (nM) | 0.1 to 100 |
| Blank response (%) | 4.35 ± 0.27 |
| *B<sub>max</sub>* (%) | 12.8 ± 1.6 |
| *K<sub>app</sub>* (nM) | 0.34 (95 % CI 0.15 to 0.57) |
| Model R<sup>2</sup> | 0.80 |
| Lowest level detected, Holm p < 0.05 (nM) | 1 |
| CV across standard levels (%) | 7 to 52 |
| Specificity ratio at 100 nM (antibody / no antibody) | 3.6 (p = 0.011) |

### Batch quality control

Baseline *R_ct_*_,0_ differed between test days (ANOVA p < 0.001): day 1, 8772 ± 262 Ω; day 2, 9552 ± 239 Ω; day 3, 9183 ± 117 Ω. Across all cards, the baseline coefficient of variation was 4.6 %. Baseline *R_ct_*_,0_ correlated negatively with the response across the standards (r = −0.68, p = 0.002).

### Elephant serum extracts against the reference immunoassay

Mean *ΔR_ct_* ranked the four extracts in the same order as the reference immunoassay (Spearman ρ = 1.00, n = 4, p = 0.083; Fig. 4; Table 3). The dexamethasone-treated extract gave the lowest response (9.24 ± 1.23 %) and the fatal case the highest (25.69 ± 2.65 %). With n = 4, the rank correlation cannot establish significance, so we report it descriptively.

**Figure 4.**
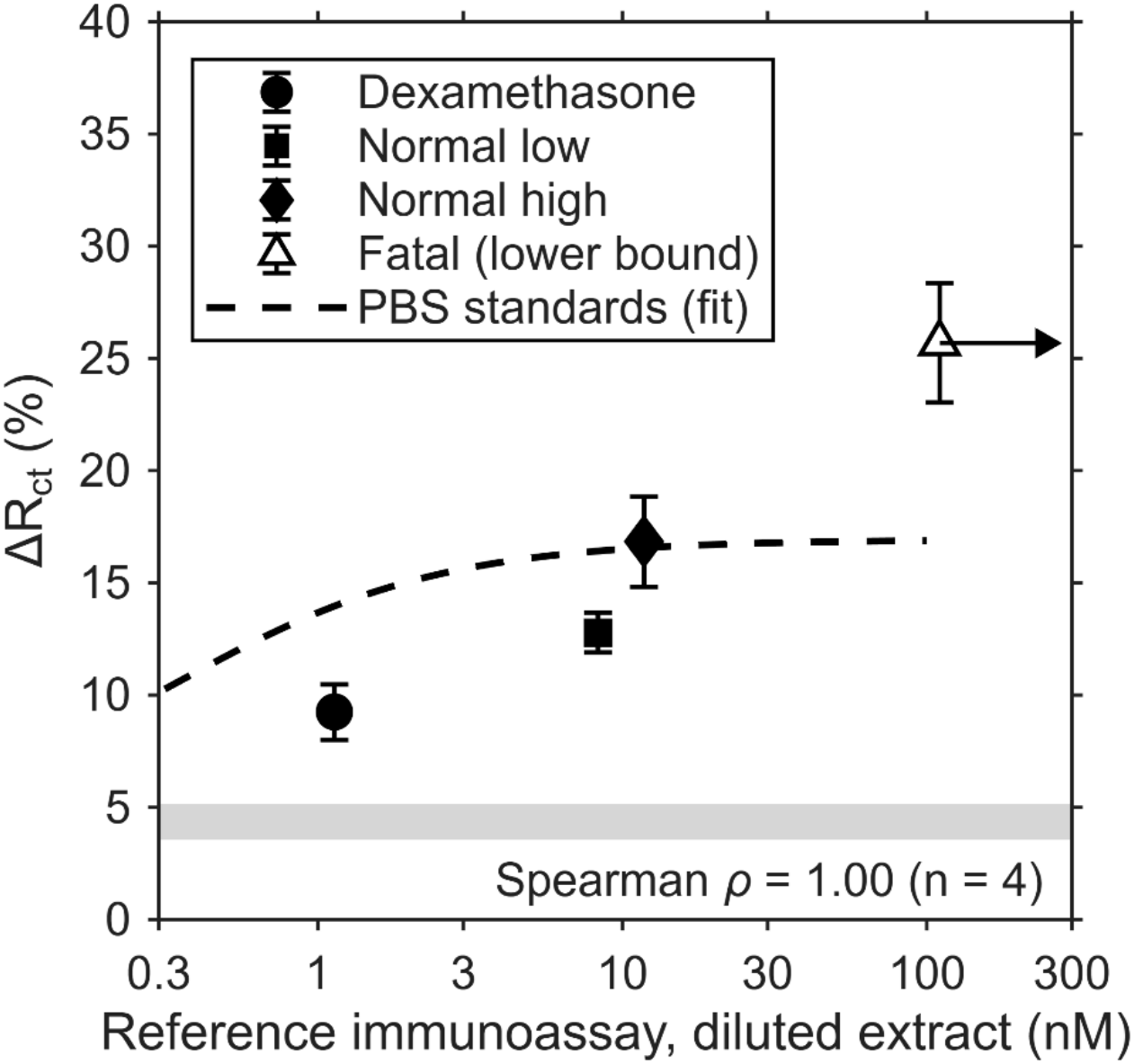
Elephant serum extracts on the cortisol immunosensor, plotted against the reference immunoassay (Asian elephant, *Elephas maximus*; four extracts, n = 3 sensors each). Symbols show mean ± SD *ΔR_ct_* (%) for each extract. The x-axis gives the reference-assay value of each 2-fold-diluted extract (nM cortisol equivalents). The fatal-case point is a lower bound, shown with an arrow. The dashed line is the Langmuir fit to the PBS standards, drawn over 0.1 to 100 nM for reference only; it does not give extract concentrations. The grey band is the blank mean ± 3σ. Spearman ρ = 1.00 (n = 4, p = 0.083).

**Table 3.** Sensor response and reference-assay values for the four elephant serum extracts. Sensor values are mean ± SD of three sensors. Reference values are from the Chester Zoo immunoassay, converted from ng/mL to nM (362.46 g/mol) and divided by the 2-fold dilution. The fatal-case reference value is a lower bound.

| **State** | **Sensor *ΔR<sub>ct</sub>* (%), mean ± SD** | **Reference assay, diluted 2-fold (nM)** |
|---|---|---|
| Dexamethasone-treated | 9.24 ± 1.23 | 1.13 |
| Normal low | 12.78 ± 0.89 | 8.32 |
| Normal high | 16.83 ± 2.00 | 11.79 |
| Fatal case | 25.69 ± 2.65 | ≥ 110 (lower bound) |

*Reference values are the Chester Zoo results (undiluted: 2.26, 16.6, 23.6 and ≥ 220.7 nM) divided by the 2-fold dilution. The fatal-case reference lies above the top standard, so it is a lower bound. Table 3 gives the values for each extract.*

## Discussion

The four elephant serum extracts ranked in the exact order of the reference immunoassay, and the sensor detected cortisol from 1 nM in buffer with a response 3.6-fold above a sensor lacking antibody. Rank order, rather than absolute serum concentration, forms the main result of this proof-of-concept study.

The Langmuir isotherm fitted the calibration standards better than the Hill model (AICc 104.6 against 107.5), yielding *B*_max_ = 12.8 ± 1.6% and *K*_app_ = 0.34 nM (bootstrap 95% CI 0.15 to 0.57 nM; Fig. 3). Responses rose from 6.54% to 14.99% between 0.1 and 1 nM before plateauing up to 50 nM, consistent with saturation of a finite population of immobilised antibody binding sites. Above 1 nM, small changes in impedance therefore span large changes in concentration. Below 1 nM, the 0.1 nM standard varied widely (CV 52%) and did not differ significantly from the blank (Holm *p* = 0.19), placing the limit of detection between 0.1 and 1 nM (0.04 to 0.36 ng/mL).

Table 4 compares this sensor with six published cortisol biosensors across uniform nanomolar units. Reported detection limits span about 10 fM to 159 nM, though they rest on inconsistent definitions. Two studies set the limit at three standard deviations of the blank (Kämäräinen *et al*. 2018; Tuteja *et al*. 2018b), three gave no definition (Kaushik *et al*. 2014; Perkins *et al*. 2021b; Tanaka *et al*. 2024), and two reported limits below their lowest tested standard, by five orders of magnitude in one case (Perkins *et al*. 2021b; Sarkar *et al*. 2025). Our detection threshold lies strictly between two measured standards without extrapolation, and a lower limit adds little once a sensor detects the lowest concentration the application requires.

**Table 4.**
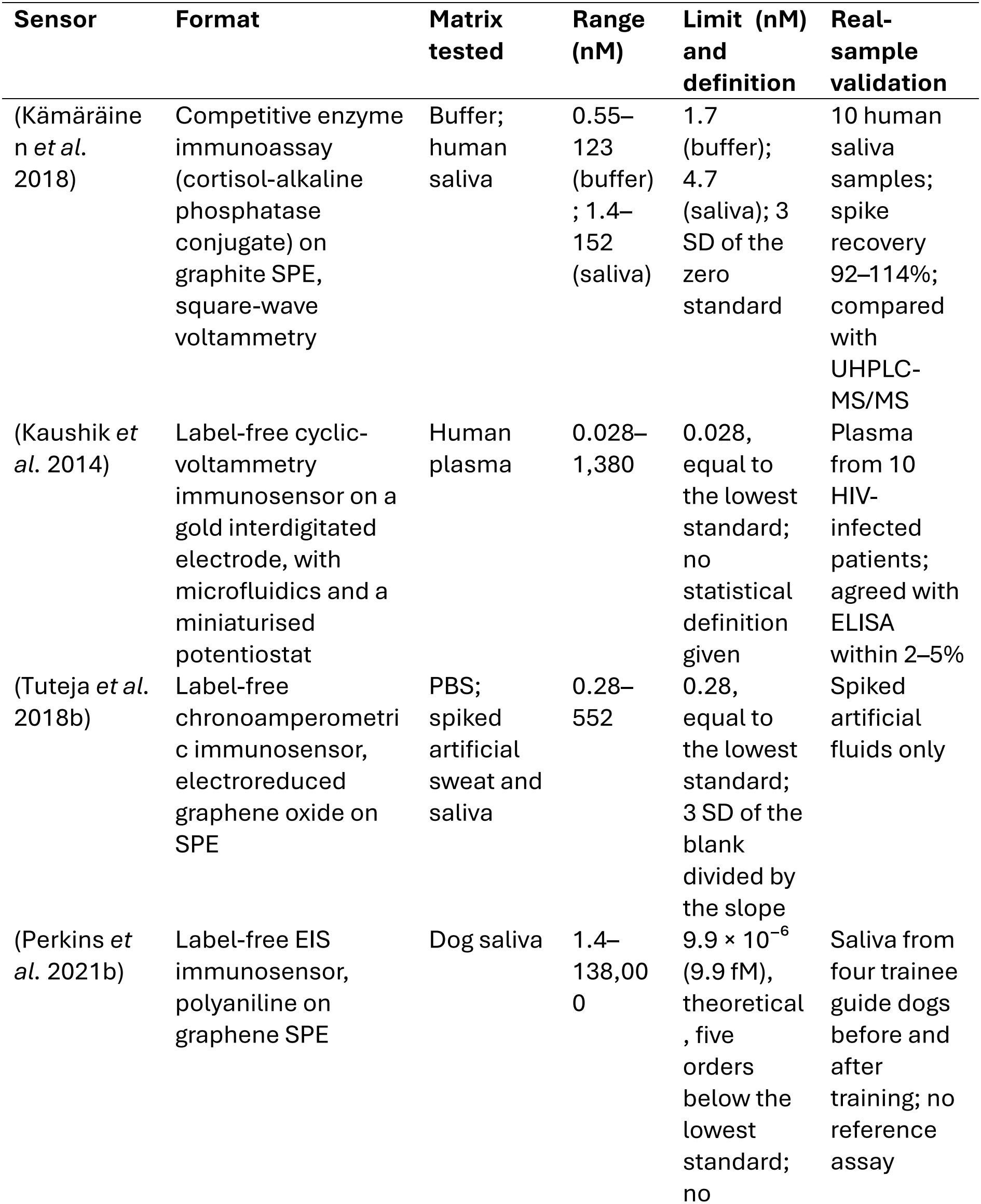
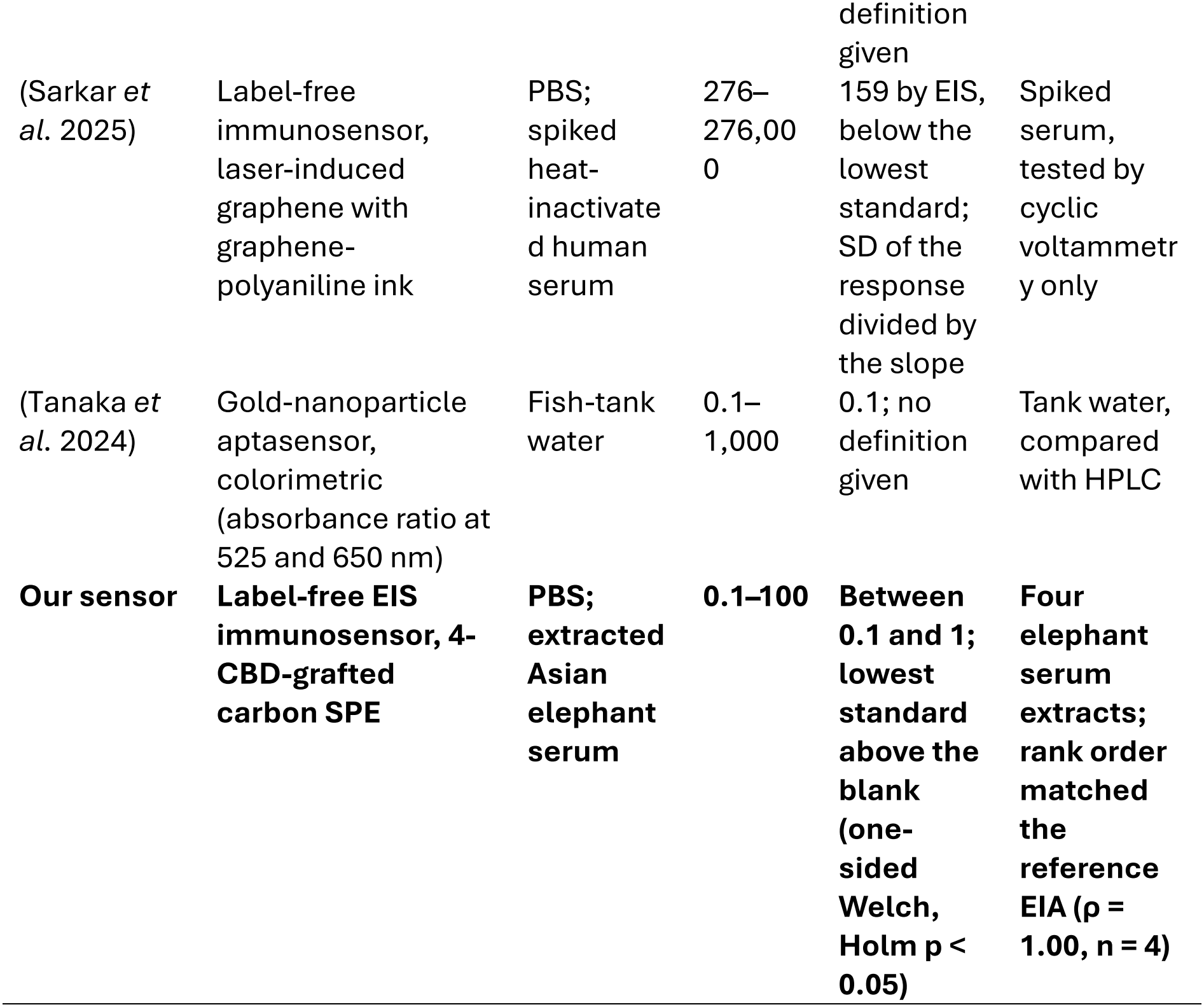
Published cortisol sensors compared with this work. All concentrations converted to nM with a molar mass of 362.46 g/mol (1 ng/mL = 2.76 nM). Limits follow each paper’s own definition and are not directly comparable. SPE, screen-printed electrode; EIS, electrochemical impedance spectroscopy; SD, standard deviation; UHPLC-MS/MS, ultra-high-performance liquid chromatography tandem mass spectrometry.

Our sensor targets a species and biological matrix that no comparator addressed. Only two comparators measured animal samples, namely dog saliva (Perkins *et al*. 2021b) and fish-tank water (Tanaka *et al*. 2024), and none measured serum from a non-human species. The detection threshold also sits well below the concentrations observed in this cohort, which spanned 1.13 nM in the dexamethasone-treated extract to at least 110 nM in the fatal case (Table 3). Even the suppressed extract gave a 9.24% response against the 4.35% blank. Furthermore, the build needs no enzyme conjugate (Kämäräinen *et al*. 2018) and no graphene or polyaniline layer (Perkins *et al*. 2021b; Sarkar *et al*. 2025; Tuteja *et al*. 2018b), relying only on a commercial carbon electrode, one electrografting step, and a 30 min incubation. Matrix validation remains the main gap. Whereas Kämäräinen et al. (2018) recovered 92 to 114% of cortisol spiked into saliva and Kaushik et al. (2015) matched ELISA within 2 to 5% in human plasma, our sensor still requires spike-recovery testing in elephant serum (Kämäräinen *et al*. 2018; Kaushik *et al*. 2014), or any other intended sample matrices. Nonetheless, this proof of concept demonstrates that our sensor is capable of detecting endogenous hormone, a crucial first step in further development of this technique.

While the monoclonal capture antibody (clone F4P1A3) binds cortisol as its primary target, manufacturer specifications report 100% cross-reactivity with cortisone, 55% with 11-deoxycortisol, and 45% with prednisolone. In biological extracts containing mixed endogenous steroids, the sensor therefore reports total immunoreactive glucocorticoid load expressed in cortisol equivalents rather than isolated cortisol alone. Because no cross-reactivity data are available for dexamethasone, residual exogenous steroid may also contribute to the signal from the dexamethasone-treated extract. The reference immunoassay uses a different polyclonal antibody (R4866) with its own distinct cross-reactivity profile (Edwards *et al*. 2019; Fanson *et al*. 2013). Comparing rank order rather than absolute values is therefore the appropriate benchmark when two immunoassays differ in cross-reactivity and calibration.

The extracts ranked in the exact reference order (Spearman *ρ* = 1.00, *n* = 4; Fig. 4, Table 3), rising from the dexamethasone-treated extract (9.24 ± 1.23%) through normal low (12.78 ± 0.89%) and normal high (16.83 ± 2.00%) to the fatal case (25.69 ± 2.65%), with no overlap between mean ± SD ranges. Because four points cannot reach *p* < 0.05 under a two-sided rank test (minimum possible *p* = 0.083), we report this correlation descriptively.

The extracts departed from the PBS calibration curve. The dexamethasone-treated extract (1.13 nM by reference) gave 9.24%, below the 14.99% response from 1 nM cortisol in PBS, whereas the normal-high extract (11.79 nM) gave 16.83%, close to the 16.58% response from 50 nM. Residual serum components, material carried through extraction, and differing antibody cross-reactivity could each contribute, and the present dataset cannot separate them. In PBS, non-specific adsorption added only 1.1 percentage points above the blank (no-antibody control 5.47% against blank 4.35%, *p* = 0.015), but we ran no no-antibody control in extracted serum. We therefore report impedance responses and rank order rather than converted concentrations, leaving spike-recovery in extracted elephant serum as the route to quantification.

The limitation from this work is linked to the numbers. Four extracts from three animals, each sampled at one time point, support no biological conclusions about individuals or populations. For the purposes of proof of concept, serum was extracted to provide endogenous hormone with as few potential interfering substances as possible, but this does also result in unbound (free) and bound-cortisol quantification combined, which does not imply active cortisol concentration in these samples. In addition, the 0.1 to 1 nM step coincided with one test day and card lot, and baseline *R_ct_*_,0_ differed between days (ANOVA *p* < 0.001) while correlating negatively with sensor response (*r* = −0.68), meaning batch effects may distort the region near the detection threshold. The assay also requires a blood draw and solvent extraction, limiting its use where sampling stress matters. However, other alternative sampling collection, such as saliva or other secretions, could provide alternative avenues for less invasive sampling.

Three steps separate this bench assay from a field reader. A portable instrument must replace the benchtop potentiostat; Kaushik et al. (2015) ran cortisol voltammetry on a miniaturised potentiostat, and a single-frequency impedance reading could replace the full 100 kHz to 0.1 Hz sweep (Kaushik *et al*. 2015). A direct serum format, or a minimally invasive matrix such as saliva, must replace solvent extraction and drying. Finally, calibration must hold across electrode lots, given the day effect on baseline *R_ct_*_,0_.

## Conclusion

A label-free impedimetric immunosensor on 4-CBD-grafted screen-printed carbon electrodes detected cortisol from 1 nM in buffer, generating a response 3.6-fold higher than a sensor lacking antibody. The binding response saturated above 1 nM ( *K*_app_ = 0.34 nM). Because the capture antibody cross-reacts with cortisone and related steroids, the readout reports total immunoreactive glucocorticoid load expressed in cortisol equivalents. Across four serum extracts from three Asian elephants, the sensor reproduced the exact rank order of the reference immunoassay from dexamethasone suppression to fatal illness. Matrix departure from the buffer curve means the assay currently ranks samples rather than quantifying absolute concentrations, so spike-recovery testing in elephant serum, exploration of unextracted serum or other sample matrices, and validation across larger cohorts must precede routine welfare screening.

### Animal welfare implications

Effective welfare assessment requires the integration of behavioural, physiological and health-based indicators to understand how animals experience their environment. Glucocorticoid monitoring is widely used because activation of the hypothalamic-pituitary-adrenal (HPA) axis can provide insight into how animals respond to management practices, environmental change, social events and disease. However, laboratory-based hormone analyses often involve delays between sample collection and result generation, limiting their utility for rapid welfare assessment and decision-making.

The findings of this proof-of-concept study suggest that biosensor technology could provide a practical means of obtaining endocrine information more rapidly than traditional laboratory approaches. If validated against established immunoassays and across larger populations, such tools could support welfare monitoring by allowing any animal care team to evaluate physiological responses to events such as social introductions, enclosure modifications, transport, veterinary procedures, training programmes and changes in husbandry. Earlier identification of sustained elevations in glucocorticoid activity may enable more timely investigation of potential welfare challenges and support evidence-based management interventions.

Importantly, glucocorticoid measures should not be interpreted as direct measures of animal welfare in isolation. Cortisol responses can occur during both positive and negative experiences and therefore require interpretation alongside behavioural observations, clinical findings and knowledge of an individual’s history and context. The greatest welfare value of this technology may lie in its ability to provide an additional, non-invasive, real-time, objective source of information that complements existing welfare assessment frameworks.

Future development of the platform for minimally invasive or non-invasive sample types, including saliva, urine, faeces, or other biological substances such as adipose sweat could further reduce sampling burden while increasing opportunities for routine welfare monitoring. Nevertheless, this study represents an initial proof of concept involving a small number of elephant serum samples, and further validation is required before the technology can be used to support welfare decisions for individual animals.

## Competing interests

None.

## Acknowledgements

Funding for this project was provided through Nottingham Trent University’s UK Partnership Award 2026 and with support from Chester Zoo’s endocrine laboratory. The authors gratefully acknowledge the elephant care staff, veterinary teams, and endocrinology personnel whose clinical expertise and dedication contributed to the collection and preservation of the biological samples used in this study. We are particularly mindful that some samples were obtained during periods of illness and, in certain cases, from animals that subsequently died from causes unrelated to this research. By making retrospective use of these valuable samples, we hope to honour the contribution of these animals and support the advancement of scientific knowledge that may contribute to improved animal welfare, health monitoring, and evidence-based management for animals in human care.

## Data availability statement

Equivalent-circuit fit parameters, per-card results and the MATLAB analysis script can be found on a zendo repository. DOI to be generated upon paper acceptance.

## Notes

### Competing Interest Statement

The authors have declared no competing interest.

